# ReVSeq Visuals: Rapid, Extensible Viral Sequence Visualizations for Genomic Surveillance

**DOI:** 10.64898/2026.12.04.771374

**Authors:** Charlyne Bürki, Mara Neacşu, Louis du Plessis, Tanja Stadler

## Abstract

**Summary:** ReVSeq Visuals is a modular framework for building interactive dashboards that combine read-level sequencing quality, phylogenetic context, and spatiotemporal metadata for co-circulating viruses. Requiring only minimal configuration, it extends established tools such as Nextclade and Nextstrain, giving public health professionals and collaborators in multi-center studies an up-to-date view of genomic surveillance data, as illustrated on respiratory viruses sampled in Switzerland from 2023 to 2025.

**Availability and Implementation:** ReVSeq Visuals is freely available under the MIT license at https://github.com/charlynebuerki/ReVSeq-dashboard (DOI https://doi.org/10.5281/zenodo.23779064) and the Swiss dashboard is available at https://revseq.charlynebuerki.com/. It is mainly implemented in Python in a Django framework.

**Contact and Supplementary Information:** Charlyne Bürki, the dashboard-building tutorial is available at: https://charlynebuerki.github.io/ReVSeq-dashboard/README.html

## 1 Introduction

Viral genomic surveillance provides information on the evolutionary history and spread of viruses, shedding light on the rise and fall of mutations and the emergence of variants. Complemented by polymerase chain reaction (PCR) testing and relevant patient metadata, it is a central pillar of a comprehensive public health surveillance program to counter viral threats. Affordable whole-genome sequencing and open data-sharing databases allow viral genomes to be placed in the context of global viral diversity, providing health experts with timely information on evolving epidemics.

Genomic surveillance is constrained by two data-processing bottlenecks: the reliance on bioinformatics workflow expertise to process genomic data and the difficulty of developing new tools that process the considerable volume and complexity of raw sequencing data into insightful surveillance program-specific results. The rapidly evolving nature of viruses requires tools that both support regular data updates and scale well with the diversity of the pathogens monitored. Although tools such as Nextclade [1] and Nextstrain [5] have bridged this gap by providing rapid quality-control metrics based on phylogenetic analysis and web-based visualizations, as standalone tools, they provide only a partial view of the produced data. In particular, the underlying sequencing data used to derive analytics is based on generated consensus genomes, which assume a pre-existing working bioinformatics pipeline separate from these tools. Although Nextclade can flag consensus sequences as potentially problematic, it does not provide feedback on the sequencing depth of individual sequences, nor genomic regions that suffer from poor sequencing coverage. Moreover, Nextclade does not provide any metagenomics support, making it impossible to gain insights such as the existence of co-infections in a single sample without additional post-processing.

We present ReVSeq Visuals (**R**apid, **E**xtensible **V**iral **Seq**uence **Visual**izations), a configurable framework for building dashboards that integrates visualizations associated with sequencing quality, phylogenetic context, and spatiotemporal spread. Beyond consensus genomes, it draws on raw sequencing data and associated metadata such as PCR tests and sampling locations. Originally developed to visualize co-circulating respiratory viruses in Switzerland [2], we have modularized the framework to cover different use cases, such as adding new pathogens or sampling regions, with minimal configuration. Data updates are also integrated automatically, allowing multi-center studies to share an up-to-date view with collaborators. To assist in configuration, we developed a step-by-step tutorial in which users build, configure, and deploy a dashboard from a synthetic multi-pathogen dataset.

## 2 ReVSeq Visuals: architecture and features

ReVSeq Visuals is structured into two distinct parts: a *Data Curation* component for processing and harmonizing the input data, and a *Visualization* component, a Django web application (version 5.0.6), which renders the interactive modules for each configured strain (see pipeline schematic in Fig. 1). A single configuration file lists the strain pages to display and assign specific modules. All data are pre-computed to keep rendering fast, and the data folder is scanned periodically so that updates are integrated automatically. Installation, configuration and Docker [9] deployment are documented in the Github repository and tutorial.

**Figure 1.**
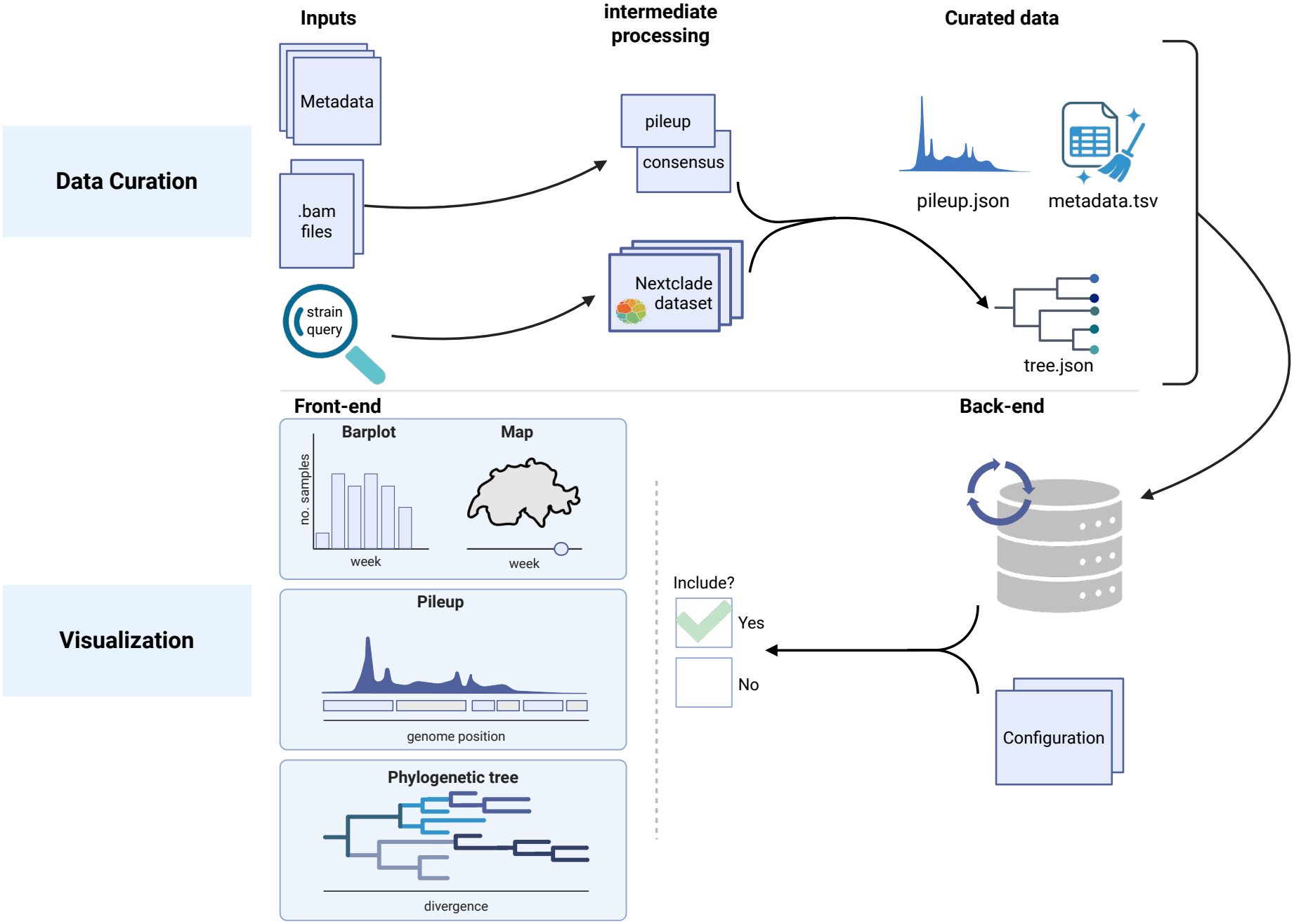
ReVSeq Visuals consists of two components: a back-end *Data Curation* component which formats the required input data, and the *Visualization* component which allows for flexible configuration of up to three types of visualization modules including spatio-temporal, genomic quality, and phylogenetic visualizations. The strains and desired modules for each can be set and configured in the configuration file. Data updates are continuously integrated into the dashboard.

### 2.1 Data Curation

The component produces three types of files: a curated metadata table and, for each strain, a genome-quality JSON file and an Auspice phylogeny JSON file. The metadata file includes at least a sample identifier, the strain(s) identified in the sample, and the sampling date and location and is curated by a self-contained Snakemake workflow [10]. It can optionally record whether the strain(s) identified by sequencing match the PCR result. Genome-quality files are computed from per-base depth pileup files (both .txt and .tsv files are supported) generated from BAM files with minimap2 [7] (with default parameters for short genomic reads), Samtools and BCFtools [4]. By default, they contain the per-base pair (bp) sequencing depth median and inter-quartile range (IQR) of all the samples associated with that strain. Individual, sample-specific coverage can also be reported. Phylogenies are built from a multi-sequence FASTA file of each strain’s consensus genomes, using one of two Snakemake workflows. Where a Nextclade dataset exists (see the list of supported Nextclade datasets at https://github.com/nextstrain/nextclade_data/tree/release/data/), the pipeline automatically fetches it using the Nextclade CLI and study sequences are placed onto its reference tree [1]. Otherwise, background sequences are fetched from GenBank [14] and a mutation tree is computed, which is equivalent to hosting a local Nextclade dataset. A library of reference genomes and annotations (.gb files) is provided and can be extended.

### 2.2 Visualization

A home page summarizes sequencing efforts across all strains as weekly time series of cases, optionally shown alongside PCR testing data, together with a map of sampling locations. Each strain page can combine up to three currently-supported modules:

1. **spatiotemporal:** this module contains weekly counts of sequenced, and optionally PCR-detected, samples, colored by substrain where relevant. The counts are associated to a regional map with a time slider. Hovering over regions displays the weekly count and, where available, the proportion of sequencing to PCR matches. The region map requires a .geojson file.
2. **genome quality:** this module displays sequencing depth along the genome on a log10 scale, synchronized with a genome annotation track. Users can switch between resolutions such as the aggregate median and IQR, individual samples (up to 30), and substrain comparison, if available. Segmented genomes are shown segment by segment. Users can interact by zooming into regions of interest and hovering over genomic coordinates, which display specific depth coverage for that point.
3. **phylogenetic tree:** this module contains the interactive Nextstrain tree and diversity panel [5], with study samples highlighted. All Auspice functionality is kept, including clade assignment, for viruses with existing clade nomenclature such as SARS-CoV-2 [12] and Influenza (A/H1N1, A/H3N2, B) [11], mutation details, metadata coloring and data download. For segmented viruses, a single segment is shown (HA for influenza).

When the metadata contain within-sample co-infections with different virus strains, an optional page shows a co-infection matrix, the relative frequency of each co-infecting strain and co-infections’ joint-genome quality profiles. New modules can be added to the codebase as needed.

## 3 Application

We deployed ReVSeq Visuals on 649 respiratory virus samples collected across Switzerland in two longitudinal studies: a non-targeted multi-viral survey (2023/24) [2] and a targeted surveillance program (2024/25) (Supplementary Table SS1 for collected strain details). We obtained 664 viral genomes covering 14 virus strains, including 15 co-infections. Each sample is linked to its sampling date, canton, and PCR result. For generating phylogenies we used existing Nextclade datasets for SARS-CoV-2, RSV-A and RSV-B, Influenza A (H1N1 and H3N2, HA), Influenza B (Victoria, HA) and HMPV. For HPIV-1,2,3,4 and the four seasonal coronaviruses (229E, HKU1, NL63 and OC43), we curated specific Nextclade datasets. The dashboard is hosted at https://revseq.charlynebuerki.com/. On its home page, the sequencing and PCR time series of all viral strains can be directly compared, showing where the two detection methods differ.

### 3.1 RSV-A/B in Switzerland

The RSV-A/B page displays 137 sequences (100 RSV-A, 37 RSV-B) and demonstrates the insight each module provides (Fig. 2). The spatiotemporal module (Fig. 2A) illustrates that RSV-A dominated in 2023/24, while the share of RSV-B rose towards the end of the 2024/25 season (February–March 2025). This shift is invisible in the PCR time series because the PCR assay does not distinguish subtypes. The genome-quality module (Fig. 2B) confirms deep coverage (above 1000X) across the genome except for the first and last ~ 30 bp. The IQRs for RSV-A and RSV-B overlap, indicating similar sequencing performance for both subtypes, and the individual view shows the variation between samples. The phylogeny module (Fig. 2C) places all RSV-B samples within clade B.D.E.1 and its descendants, whereas RSV-A samples fall into four clades (A.D.1, A.D.2, A.D.3, A.D.5). This suggests that, in this particular window, RSV-A epidemics in Switzerland consisted of several co-circulating lineages, while RSV-B was more homogeneous. Finally, we observed 7 co-infections of RSV-A/B with other viruses, the most frequent being seasonal coronavirus OC43 (N=3). Combined, co-infected RSV-A/B samples represented 5.1% of all collected RSV-A/B samples (Fig. S1).

**Figure 2.**
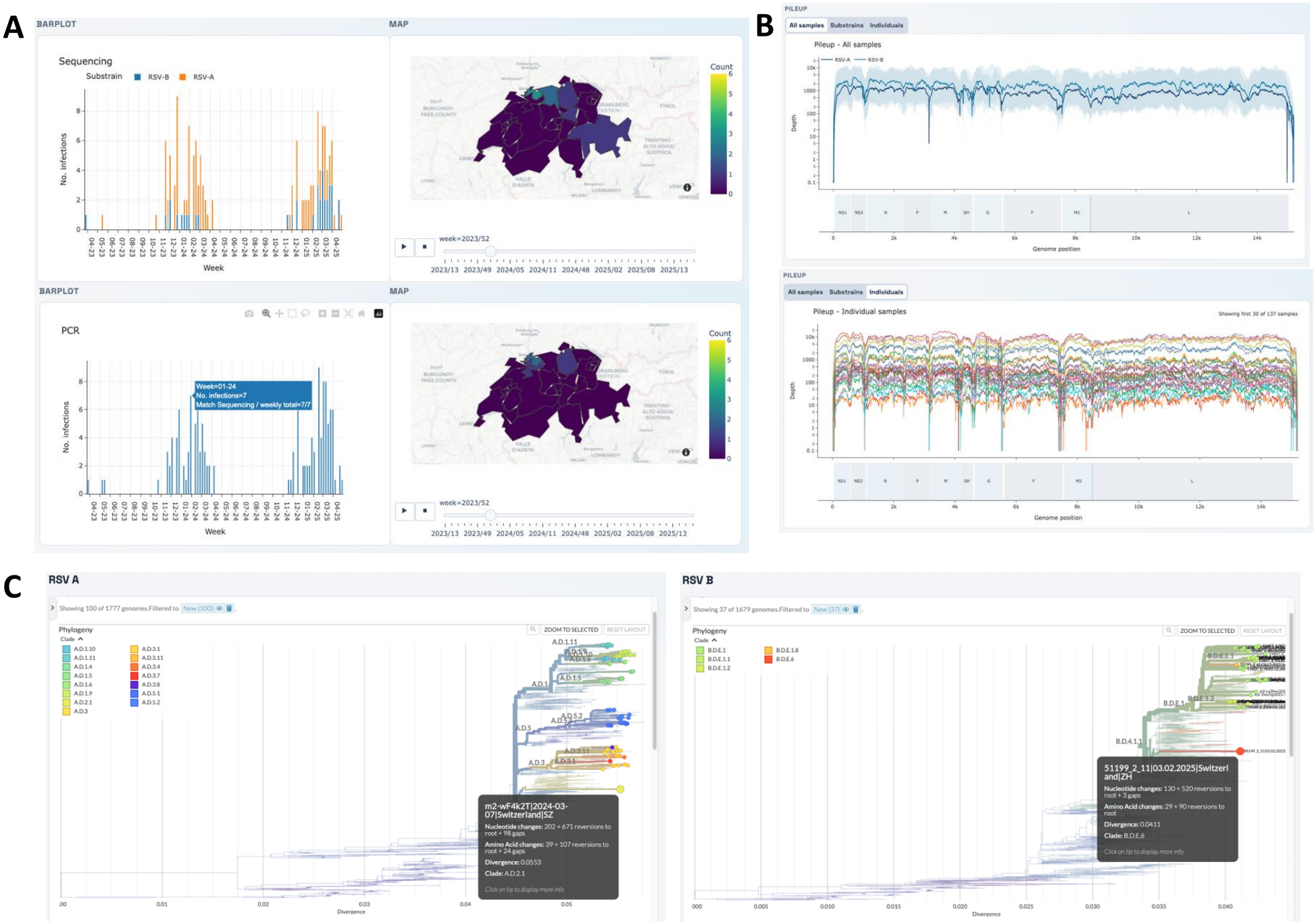
Three implemented modules from the Swiss ReVSeq Visuals dashboard RSV-A/B substrain view with the A. spatiotemporal module visualizing both the sequencing and PCR counts with hoverable insights about matching strain identification between PCR and sequencing, B. the genome quality module presenting two views of sequencing depth plotted on a log10 scale: one for the median and IQR of both substrains and one for individual genome quality (limited to 30 samples) annotated with genes, and C. annotated phylogenetic mutation trees of each subtype generated with Nextclade datasets [1], overlaid with the study samples. For more details, head to https://github.com/charlynebuerki/ReVSeq-dashboard

### 3.2 Portability and Reproducibility

To show that the framework transfers to new data and users, we provide an accompanying tutorial that builds a complete dashboard from 20 synthetic samples covering RSV-A/B, Influenza A (H3N2) and HPIV-3, including one co-infection. The HPIV-3 phylogeny uses a tailored Nextclade [1] dataset built from GenBank sequences, so the tutorial covers both custom-made data sets and traditional pre-existing Nextclade datasets. A coverage gap planted in the RSV-A G gene of three samples illustrates how the genome-quality module flags poorly sequenced regions. The full workflow, from BAM files to a deployed dashboard, runs in a few minutes in GitHub Codespaces without local installation.

## 4 Discussion

ReVSeq Visuals was developed in response to the need for rapid quality control assessment across a spectrum of respiratory pathogens. By bringing sequencing quality, phylogenetic context and spatiotemporal spread together in a single configurable dashboard, insights from custom-made sequencing surveillance outputs are made easily accessible. Existing tools each cover part of this picture: Nextclade and Nextstrain provide clade assignment, quality control and phylogenetic visualization based on consensus genomes. Platforms such as GenSpectrum or CoV-Spectrum [3] link population-wide variant frequencies to time and geography. Read-level quality reports, by contrast, usually stay inside bioinformatics pipelines and are not propagated downstream. ReVSeq Visuals builds on these established tools rather than replacing them, adding sequencing-depth statistics derived from raw reads and assembling these alongside surveillance metadata such as PCR results or sampling location. As a result, collaborators without bioinformatics training can see uneven genome coverage, differences between PCR and sequencing, and co-infections in the same view as the phylogeny.

The framework is designed for studies on a time series of samples and that can be run over several seasons and surveillance locations. Data updates are automatically integrated, and the configuration file allows new strains or sampling regions to be added without changing the code. A strain page for a newly emerging pathogen can be set up as soon as a reference annotation is established and enough public sequences are available to build a background phylogeny.

Several limitations remain. First, ReVSeq Visuals does not replace bioinformatics pipelines and instead starts from mapped reads or consensus genomes. Building a universal pipeline that covers all sequencing approaches (hybrid-capture, amplicon-based, etc.) and technologies was outside our scope. Second, the utility of the phylogenetic tree module is limited by the existence of strain-specific clade nomenclature systems. Without a maintained clade nomenclature, mutations are not properly indexed, limiting interpretation, although automated [8, 6] nomenclature systems may close the gap. Third, phylogenies for segmented viruses are currently limited to a single segment. This limitation is easily relaxed, however we chose to only show the most-frequently sequenced segment for Influenza to improve clarity of the dashboard.

Future extensions may include time-scaled phylogenies with TreeTime [13], tables of mutation frequencies, visualising reassortment for segmented viruses with tanglegrams integration, and mapping mutations onto 3D protein structures. With the framework’s modularity, such additions can be dynamically addressed based on the needs of the user community.

## 5 Conclusion

Scaling genomic surveillance programs across many pathogens must overcome two bottlenecks: unifying fragmented bioinformatics pipelines and translating results into interpretable visualizations. With ReVSeq Visuals, we address both: we allow stakeholders of different expertise to build and share dashboards that combine sequencing quality, phylogeny, and epidemiological metadata, with minimal configuration made accessible through the accompanying tutorial. This gives a single overview of a distributed, multi-pathogen surveillance program from the users’ own surveillance data.

## 9 Data availability

ReVSeq Visuals is implemented in a Python framework available as an MIT licensed open source software via Github (https://github.com/charlynebuerki/ReVSeq-dashboard) (DOI: https://doi.org/10.5281/zenodo.23779064). The dehumanized sequencing data underlying this article are available on ENA under project PRJEB83635 at https://www.ebi.ac.uk/ena/browser/view/PRJEB83635?show=related-records and are open-access. Note that at the time of submission, only the 2023/24 data were already uploaded. Processed data used for the Swiss dashboard configuration are available in the project Github repository at https://github.com/charlynebuerki/ReVSeq-dashboard on the Swiss dashboard implementation branch.

## 10 Author contributions statement

C.B. and M.N. developed the dashboard, C.B. curated and analyzed the data. C.B. wrote the manuscript with critical inputs from L.d.P and T.S. All authors edited and revised the manuscript. L.d.P and T.S. supervised the work.

## 11 Acknowledgments

We gratefully acknowledge the public sharing of fully-open genomic sequence data generated by labs around the world. We further thank the developers of Nextstrain and Nextclade who make their tools easy to use and very useful to the community. The authors particularly thank Cornelius Roemer, Dr. Chaoran Chen, and Dr. Adrian Lison for their valuable help and feedback regarding early iterations of the dashboard. Parts of the code for ReVSeq Visuals were developed with the assistance of Claude Code (Anthropic). All AI-generated code was reviewed, tested, and revised by the authors, who take full responsibility for the software and its correctness.

## References

[1] Ivan Aksamentov, Cornelius Roemer, Emma B. Hodcroft, and Richard A. Neher. Nextclade: clade assignment, mutation calling and quality control for viral genomes. Journal of Open Source Software, 6(67):3773, November 2021.

[2] Charlyne Bürki, Matteo Carrara, Lea Fahrni, David Meyer, Anastasia Escher, Mara Neacsu, Selina Teufel, Christoph Noppen, Christiane Beckmann, Henriette Kurth, Franziska Singer, Louis du Plessis, and Tanja Stadler. Characterizing Co-Circulating Respiratory Virus Genomic Diversity in Switzerland with Hybrid-Capture Sequencing and Phylogenetic Reconstructions: Insights into the 2023/24 Season, July 2025. tex.copyright: © 2025, Posted by Cold Spring Harbor Laboratory. This pre-print is available under a Creative Commons License (Attribution-NonCommercial 4.0 International), CC BY-NC 4.0, as described at http://creativecommons.org/licenses/by-nc/4.0/.

[3] Chaoran Chen, Sarah Nadeau, Michael Yared, Philippe Voinov, Ning Xie, Cornelius Roemer, and Tanja Stadler. CoV-Spectrum: analysis of globally shared SARS-CoV-2 data to identify and characterize new variants. Bioinformatics, 38(6):1735–1737, March 2022.

[4] Petr Danecek, James K Bonfield, Jennifer Liddle, John Marshall, Valeriu Ohan, Martin O Pollard, Andrew Whitwham, Thomas Keane, Shane A McCarthy, Robert M Davies, and Heng Li. Twelve years of SAMtools and BCFtools. GigaScience, 10(2):giab008, February 2021.

[5] James Hadfield, Colin Megill, Sidney M Bell, John Huddleston, Barney Potter, Charlton Callender, Pavel Sagulenko, Trevor Bedford, and Richard A Neher. Nextstrain: real-time tracking of pathogen evolution. Bioinformatics, 34(23):4121–4123, December 2018.

[6] Noémie Lefrancq, Loréna Duret, Valérie Bouchez, Sylvain Brisse, Julian Parkhill, and Henrik Salje. Learning the fitness dynamics of pathogens from phylogenies. Nature, 637(8046):683–690, January 2025.

[7] Heng Li. New strategies to improve minimap2 alignment accuracy. Bioinformatics, 37(23):4572–4574, December 2021.

[8] Jakob McBroome, Adriano de Bernardi Schneider, Cornelius Roemer, Michael T. Wolfinger, Angie S. Hinrichs, Aine Niamh O’Toole, Christopher Ruis, Yatish Turakhia, Andrew Rambaut, and Russell Corbett-Detig. A framework for automated scalable designation of viral pathogen lineages from genomic data. Nature Microbiology, 9(2):550–560, February 2024.

[9] Dirk Merkel. Docker: lightweight Linux containers for consistent development and deployment. Linux J., 2014(239):2:2, March 2014.

[10] Felix Mölder, Kim Philipp Jablonski, Brice Letcher, Michael B. Hall, Christopher H. Tomkins-Tinch, Vanessa Sochat, Jan Forster, Soohyun Lee, Sven O. Twardziok, Alexander Kanitz, Andreas Wilm, Manuel Holtgrewe, Sven Rahmann, Sven Nahnsen, and Johannes Köster. Sustainable data analysis with Snakemake, January 2021.

[11] Richard A. Neher, John Huddleston, Trevor Bedford, Nicola S. Lewis, Ruth Harvey, Monica Galiano, Alexander M. P. Byrne, Sarah James, Derek Smith, Marta Luksza, Denis Ruchnewitz, Michael Laessig, Seiichiro Fujisaki, Shinji Watanabe, Hideki Hasegawa, Norman Hassell, David E. Wentworth, Rebecca Kondor, Yi Mo Deng, Clyde Dapat, Kanta Subbarao, and Ian Barr. Nomenclature for Tracking of Genetic Variation of Seasonal Influenza Viruses. Influenza and Other Respiratory Viruses, 20(2):e70230, 2026. tex.copyright: © 2026 The Author(s). Influenza and Other Respiratory Viruses published by John Wiley & Sons Ltd.

[12] Andrew Rambaut, Edward C. Holmes, Áine O’Toole, Verity Hill, John T. McCrone, Christopher Ruis, Louis du Plessis, and Oliver G. Pybus. A dynamic nomenclature proposal for SARS-CoV-2 lineages to assist genomic epidemiology. Nature Microbiology, 5(11):1403–1407, November 2020.

[13] Pavel Sagulenko, Vadim Puller, and Richard A Neher. TreeTime: Maximum-likelihood phylodynamic analysis. Virus Evolution, 4(1):vex042, January 2018.

[14] Eric W Sayers, Mark Cavanaugh, Karen Clark, James Ostell, Kim D Pruitt, and Ilene Karsch-Mizrachi. GenBank. Nucleic Acids Research, 48(D1):D84–D86, January 2020.

