## Supplementary materials for "ReVSeq Visuals: Rapid, Extensible Viral Sequence Visualizations for Genomic Surveillance"

Table S1: Included number of samples per strain for the Swiss dashboard implementation across the two sampling seasons (664 genomes from 649 unique samples). The 2023/24 season targeted non-specific viruses while 2024/25 focused on specific strains. In case of co-infection, each strain is reported.

| strain | 2023/2024 | 2024/2025 | Total |
| --- | --- | --- | --- |
| RSV-A | 56 | 44 | 100 |
| RSV-B | 11 | 26 | 37 |
| HMPV[*] | 29 | 3 | 32 |
| SARS-CoV-2 | 61 | 16 | 77 |
| HPIV-1 | 3 | 7 | 10 |
| HPIV-2 | 2 | 4 | 6 |
| HPIV-3 | 56 | 21 | 77 |
| HPIV-4a | 0 | 1 | 1 |
| 229E | 5 | 7 | 12 |
| HKU1 | 7 | 11 | 18 |
| NL63 | 4 | 11 | 15 |
| OC43 | 12 | 43 | 55 |
| Flu A/H1N1 | 118 | 18 | 136 |
| Flu A/H3N2 | 13 | 28 | 41 |
| Flu B | 28 | 19 | 47 |

[*] Virus not targeted in the context of the 2024/25 study.

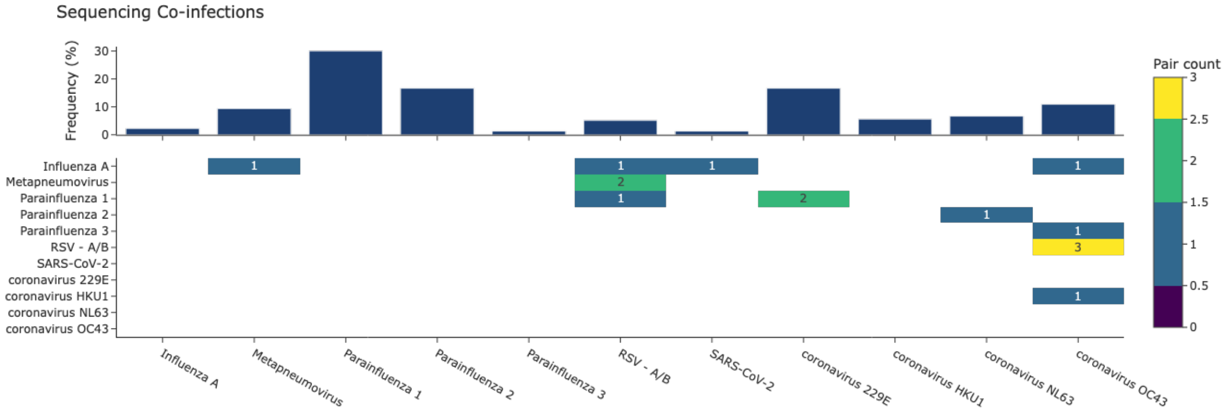


Figure S1: The co-infection module implemented for the Swiss ReVSeq Visuals dashboard. The top is the relative frequency of co-infections in the data set and the bottom is the co-infection matrix between viral strains. For more details, head to https://github.com/charlynebuerki/ReVSeq-dashboard
